# Serial Acquisition of radiofrequency pulse MOdes (SAMO) to mitigate *B*_1_^+^ inhomogeneity in diffusion MRI at 7T

**DOI:** 10.64898/2026.12.07.771235

**Authors:** Yining Chen, Warda T. Syeda, Remika Mito, Rebecca Glarin, Leigh A. Johnston, Gershon Spitz, Jennie L. Ponsford, Christopher C. Rowe, Bradford A. Moffat

## Abstract

The non-uniform distribution of the transmit radiofrequency (RF) or 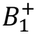 field remains a technical challenge limiting the use of diffusion MRI at ultra-high field. The aim of this study was to investigate a simple and pragmatic technique for mitigating 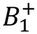 inhomogeneity in diffusion MRI at 7T, using serial acquisition of radiofrequency pulse modes (SAMO). Eleven healthy participants were scanned on a 7T MRI scanner. Two sets of diffusion MRI data were acquired serially with the RF transmit coil set to two distinct phase modes: one with a 45° phase increment (circularly polarised or CP mode) and the other with a 90° phase increment (elliptically polarised or EP mode). The two datasets were combined using a signal-to-noise ratio (SNR)-weighted averaging approach during the image processing pipeline. Compared to CP mode, SAMO enabled effective signal recovery in the lower brain regions, particularly within the cerebellum and temporal lobes. This led to increased SNR and contrast uniformity throughout the brain. The SAMO-corrected data further allowed improved downstream diffusion modelling, as demonstrated by significant reductions in the mean sum of squared errors (SSE) for tensor fitting (range: 29.6 – 61.4%, *p* < 0.01 for all regions) and fibre orientation distribution (FOD) estimation (range: 32.6 – 74.3%, *p* < 0.01 for all regions). The improved FOD reconstruction subsequently contributed to more reliable whole brain tractography. Our proposed SAMO method offers an alternative solution for mitigating 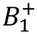 inhomogeneity in diffusion MRI at 7T, that is easy to implement and does not require dielectric pads, 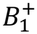 mapping, or dedicated pulse designs.

## 1. Introduction

Diffusion-weighted MRI allows *in vivo* probing of tissue microstructure within the brain, thereby making it particularly useful for a wide range of clinical and research applications [1, 2]. This technique exploits the displacement of water in biological tissues during the time interval between a pair of strong diffusion-encoding gradients, with the resulting signal attenuation giving rise to the diffusion contrast. As such, diffusion MRI suffers from an intrinsically low signal-to-noise ratio (SNR). By moving to ultra-high field (e.g., 7T), the signal increases with field strength, and therefore improved SNR in diffusion-weighted images would be expected. In practice, however, there are a series of technical challenges that can counteract these SNR gains [3], which in turn limits the use of 7T as an optimal field strength for diffusion MRI studies.

One major technical challenge for diffusion MRI at 7T is the non-uniform distribution of the transmit radiofrequency (RF) or 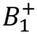 field. As the static magnetic field increases, the RF wavelength shortens to become comparable to or smaller than the dimensions of the human head, leading to wave interference effects and consequently spatial 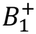 non-uniformity [4, 5]. Given that spin-echo based sequences rely on the generation of 180° refocusing pulses, diffusion MRI becomes in particular susceptible to 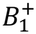 inhomogeneity. Non-uniform RF excitation causes signal intensity variations across the entire imaging volume and even results in signal dropouts in regions with low 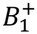 magnitude, such as the temporal lobes and cerebellum [6]. If these signal voids are not properly addressed, they can further compromise the accuracy of downstream diffusion analysis and whole brain tractography [7].

Various approaches have been proposed to mitigate 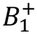 inhomogeneity. One solution involves the use of dielectric pads, which are filled with suspensions of high-permittivity materials and are placed around the subject’s head during scanning [8, 9]. Dielectric pads have been shown to improve local 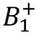 homogeneity in diffusion MRI at 7T [10], but their effectiveness can vary from subject to subject, and they may not contribute effectively to all brain regions simultaneously. Another strategy is to use adiabatic pulses, which are amplitude- and frequency-modulated RF pulses that allow more uniform flip angles to be achieved in the presence of 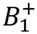 variations [11-13]. Adiabatic pulses are generally longer in duration and have higher RF power deposition; therefore, their use can be restricted by specific absorption rate (SAR) limits. A more flexible technique is parallel transmission (pTx), where multiple independently driven transmit channels are used to generate spatially distinct RF fields [14, 15]. While pTx has been demonstrated to significantly improve 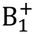 homogeneity in diffusion MRI at 7T [16, 17], it is often associated with increased imaging workflow complexity and can be subject to SAR constraints.

In this work, our aim was to investigate a relatively simple and pragmatic approach for mitigating 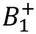 inhomogeneity in diffusion MRI at 7T. We propose a diffusion MRI acquisition scheme using serial acquisition of radiofrequency pulse modes (SAMO) [18], in which diffusion data are acquired serially with the RF transmit coil set to two distinct phase modes. The first is the circularly polarised (CP) mode with a 45° phase increment, and the second is the elliptically polarised (EP) mode with a 90° phase increment, similar in concept to the time interleaved acquisition of modes (TIAMO) method [19]. Our hypothesis was that data acquired using CP and EP modes would exhibit different but complementary 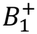 uniformity patterns, and that optimally combining the two datasets would yield more homogeneous signal coverage across the whole brain, as well as improved quantification of diffusion metrics and whole brain tractography.

## 2. Methods

### 2.1 Data acquisition

Eleven healthy participants (6M/5F, mean age 59 ± 8.9 years) underwent brain MRI scans at the University of Melbourne, all of whom were recruited as part of the Australian Imaging Biomarkers and Lifestyle study of ageing-Veterans study (AIBL-VETS). Ethical approval was obtained from the Austin Health Human Research Ethics Committee, the US Human Subjects Research Protection Office of the US Army Medical Research and Material Command, and the Australian Department of Veterans’ Affairs Ethics Committee. Informed consent was obtained from all participants prior to participation.

Diffusion MRI data were acquired on a MAGNETOM 7T Plus scanner (Siemens Healthineers, Erlangen, Germany), using an 8Tx/32Rx head coil (Nova Medical, Wilmington, MA, USA). The scans were acquired serially with the RF transmit coil in two phase modes: one set to a 45° phase increment (CP mode) between the neighbouring transmit coil elements, and the other with a 90° phase increment (EP mode) between the adjacent coil elements. These two modes were default settings provided by the current vendor. Under each RF setting, multi-shell diffusion MRI data were collected using a multi-band echo planar imaging (EPI) sequence developed by the Center for Magnetic Resonance Research (CMRR, Minneapolis, MN, USA) [20] with the following parameters: TR/TE = 7000/77 ms, matrix = 170 × 170, voxel size = 1.24 × 1.24 × 1.24 mm^3^, bandwidth = 1550 Hz/pixel, partial Fourier = 6/8, multi-band factor = 2, and parallel acquisitions (GRAPPA) acceleration factor =3. Diffusion-weighted images of *b* = 1000, 2000, and 3000 s/mm^2^ were acquired in 98 different gradient directions (with 17/31/50 volumes per shell, respectively), along with 6 *b* = 0 images. The full dataset was acquired with anterior-posterior (AP) phase-encoding direction, and an additional reverse phase-encoded (posterior-anterior or PA) *b* = 0 image was acquired for correction of susceptibility-induced distortions. The scan time for each mode was approximately 13 min, plus an additional 1 min for acquiring the PA image.

### 2.2 Combination of CP and EP modes

The SAMO-corrected images were generated offline by combining the two datasets acquired in CP and EP modes. This combination step was incorporated into the image processing pipeline described in Section 2.3. For each voxel, the weighted sum of signal intensities from the two modes was computed to produce the SAMO images:

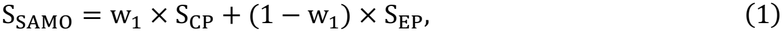

where S_CP_ and S_EP_ are the diffusion-weighted signals acquired using CP and EP modes, respectively, and w_1_ represents the weight assigned to the CP mode. The weight was calculated from the SNR of the non-diffusion-weighted images and defined as:

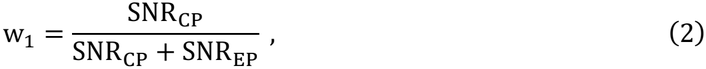

where SNR_CP_ and SNR_EP_ are the voxel-wise SNR values of the *b* = 0 images acquired in CP and EP modes. The SNR values were obtained by dividing the mean *b* = 0 images by the noise level map estimated from the full diffusion dataset using MRtrix3’s *dwi2noise* [21, 22].

### 2.3 Image processing pipeline

An overview of the diffusion MRI processing pipeline for the SAMO-corrected data is illustrated in Fig. 1. All software packages used for image processing were from MRtrix3 [22], ANTs [23], FSL [24], and FreeSurfer [25].

**Fig. 1.**
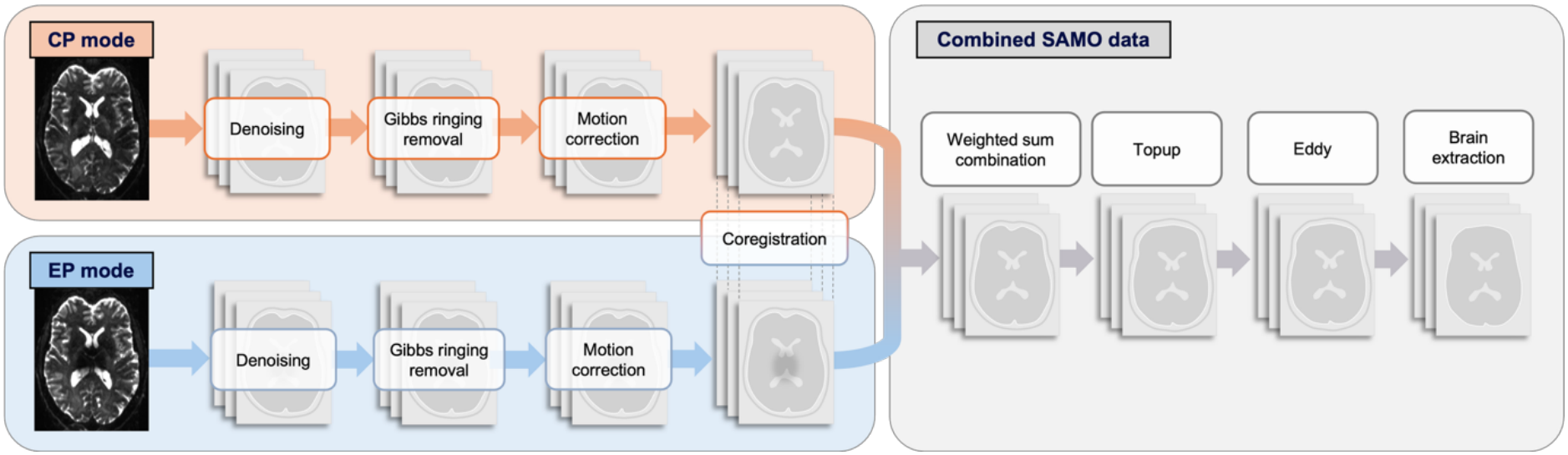
Overview of the SAMO diffusion MRI processing pipeline. Diffusion-weighted images acquired using CP and EP modes were processed separately with denoising, Gibbs ringing removal, and motion correction. The two datasets were then coregistered and combined on a voxel-by-voxel basis using an SNR-weighted sum method. Following combination, the SAMO-corrected data underwent susceptibility distortion correction (*topup*) and eddy current and motion correction (*eddy*). Lastly, brain extraction was performed.

Firstly, denoising [21] and Gibbs ringing removal [26] were performed separately on the diffusion data acquired in CP and EP modes, using MRtrix3’s *dwidenoise* and *mrdegibbs*. Next, rigid motion correction was applied to each dataset using ANTs (*antsMotionCorr*) to minimise image misalignment caused by subject movement prior to the coregistration step. The bvec text file containing gradient direction information was subsequently updated using *antsMotionCorrDiffusionDirections*. Then, the first *b* = 0 volume acquired in EP mode was aligned with the first *b* = 0 volume from the CP mode via a rigid transformation (*antsRegistrationSyNQuick*.*sh*), and the same transform was applied to the full EP dataset using *antsApplyTransforms*. Immediately following coregistration, the two sets of data were combined on a voxel-by-voxel basis by computing the weighted sum of the diffusion signal intensities, as described in Section 2.2. The combined SAMO data were then corrected for susceptibility-induced distortions [27] and eddy current and motion distortions [28, 29] using FSL’s *topup* and *eddy*. Finally, a brain mask was extracted from the SAMO images using the SynthStrip tool [30].

### 2.4 Diffusion analysis

Further diffusion analysis were performed on the preprocessed data to evaluate the effect of SAMO on the quantification of diffusion tensor metrics and whole brain tractography. A diffusion tensor model was fitted to the *b* = 0 and *b* = 1000 s/mm^2^ images from both CP mode and SAMO-corrected data, using weighted least squares [31] with MRtrix3’s *dwi2tensor* tool. The mean diffusivity (MD) and colour-coded fractional anisotropy (FA) maps were derived.

To perform whole brain tractography, the response functions for each subject were estimated [32], and fibre orientation distributions (FODs) were reconstructed using multi-shell, multi-tissue constrained spherical deconvolution (MSMT-CSD) [33]. Each subject’s multi-tissue compartment parameters underwent bias field correction and intensity normalisation [34]. Then, study-specific population FOD templates were generated separately for the CP mode and SAMO-corrected datasets using a registration and averaging approach [35], and whole brain probabilistic tractography was performed based on the population FOD template. Twenty million streamlines were initially generated, and subsequently filtered to ten million using the SIFT method to reduce reconstruction biases [36].

The quality of the diffusion tensor fitting was assessed by comparing the measured diffusion-weighted signals with the signals predicted from the tensor model. For each voxel, the predicted signal was generated using the -predicted_signal option of *dwi2tensor*, and the normalised sum of squared errors (nSSE) between the measured and predicted signal was calculated as follows:

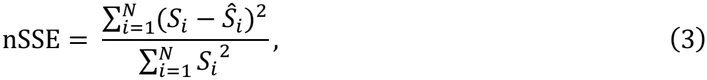

where *S*_*i*_ and *Ŝ*_*i*_ are the measured and predicted signals for the *i*-th diffusion volume, respectively, and *N* is the number of diffusion volumes. The same approach was used to quantify the errors in FOD reconstruction, by using the -predicted_signal option of *dwi2fod* from MRtrix3. The nSSE values were then calculated.

### 2.5 Statistical analysis

To compare regional nSSE values of the tensor fitting and FOD reconstruction between the CP mode and SAMO-corrected data, each subject’s diffusion-weighted images were registered to the MNI152 standard space using a symmetric normalisation transformation implemented in ANTs [37]. The inverse transforms were then applied to nine anatomical structure (i.e., caudate, cerebellum, frontal lobe, insula, occipital lobe, parietal lobe, putamen, temporal lobe, thalamus) atlases defined in the MNI152 space to align them with individual subject’s diffusion space. The mean nSSE values were extracted for each region-of-interest (ROI) and then averaged across 11 subjects.

The Wilcoxon signed-rank test was applied to statistically compare differences in nSSE values between the CP mode and SAMO-corrected datasets. All *p*-values were reported after Bonferroni correction.

## 3. Results

### 3.1 Comparison of CP mode and SAMO-corrected images

Diffusion MRI data acquired using CP and EP modes exhibited distinct patterns of 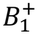 non-uniformity throughout the brain (Fig. 2). In CP mode, reduced signal intensity and signal dropouts were observed in the lower brain regions, including the cerebellum, temporal lobes, and inferior parts of the occipital lobes. The EP mode showed well preserved signals in these areas, whereas signal loss was evident in the central and frontal regions of the brain. By combining signals from the two modes, SAMO correction led to signal recovery in the lower parts of the brain and enhanced image uniformity across the whole brain.

**Fig. 2.**
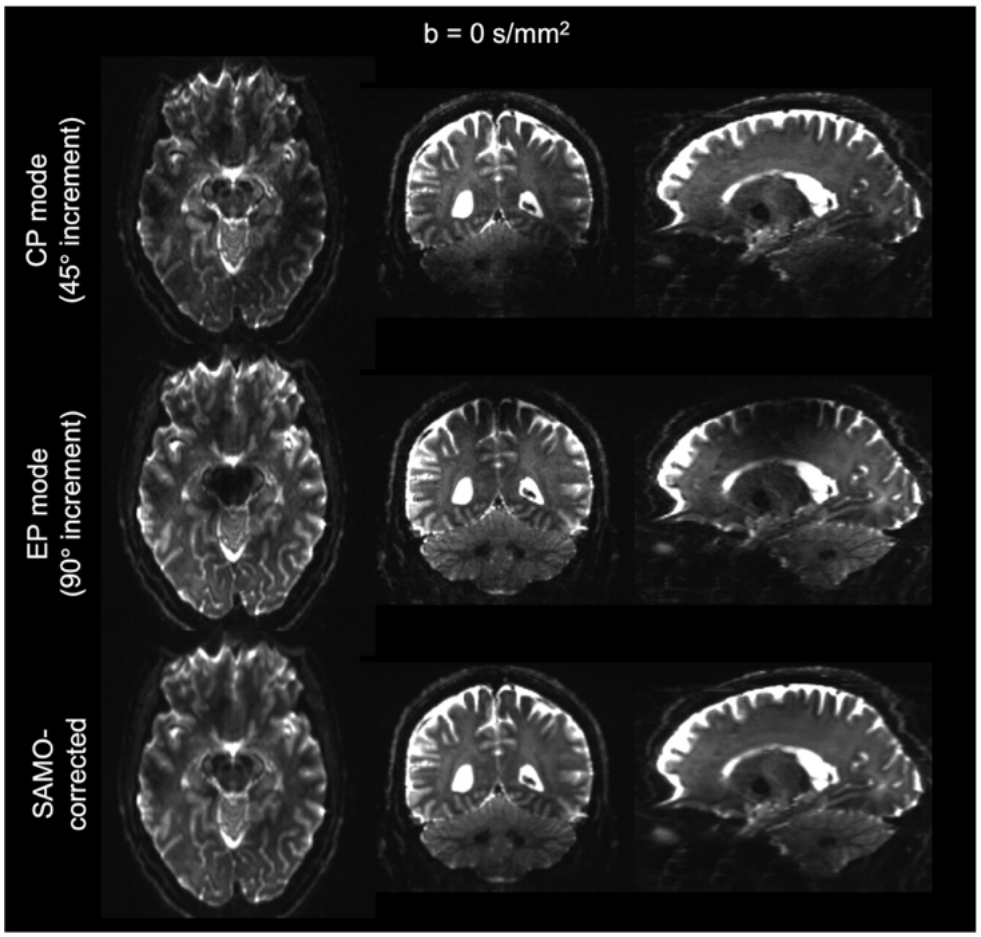
Representative *b* = 0 images of diffusion MRI data acquired at 7T using CP mode (top row), EP mode (middle row), and after SAMO correction (bottom row). The images shown were not corrected for susceptibility-induced or eddy-current distortions.

The SNR maps for the CP mode and SAMO-corrected data were calculated from the non-diffusion-weighted images, as shown in Fig 3. The CP mode data exhibited a spatially non-uniform SNR distribution, which is characterised by significantly lower SNR in the inferior parts of the brain and central brightening [5]. After SAMO correction, improved SNR homogeneity was observed throughout the brain, and the SNR gain was most pronounced in the lower peripheral regions. Although a slight decrease in SNR was noted in the central brain region due to the inclusion of EP mode data, this area already exhibited sufficiently high SNR in CP mode.

**Fig. 3.**
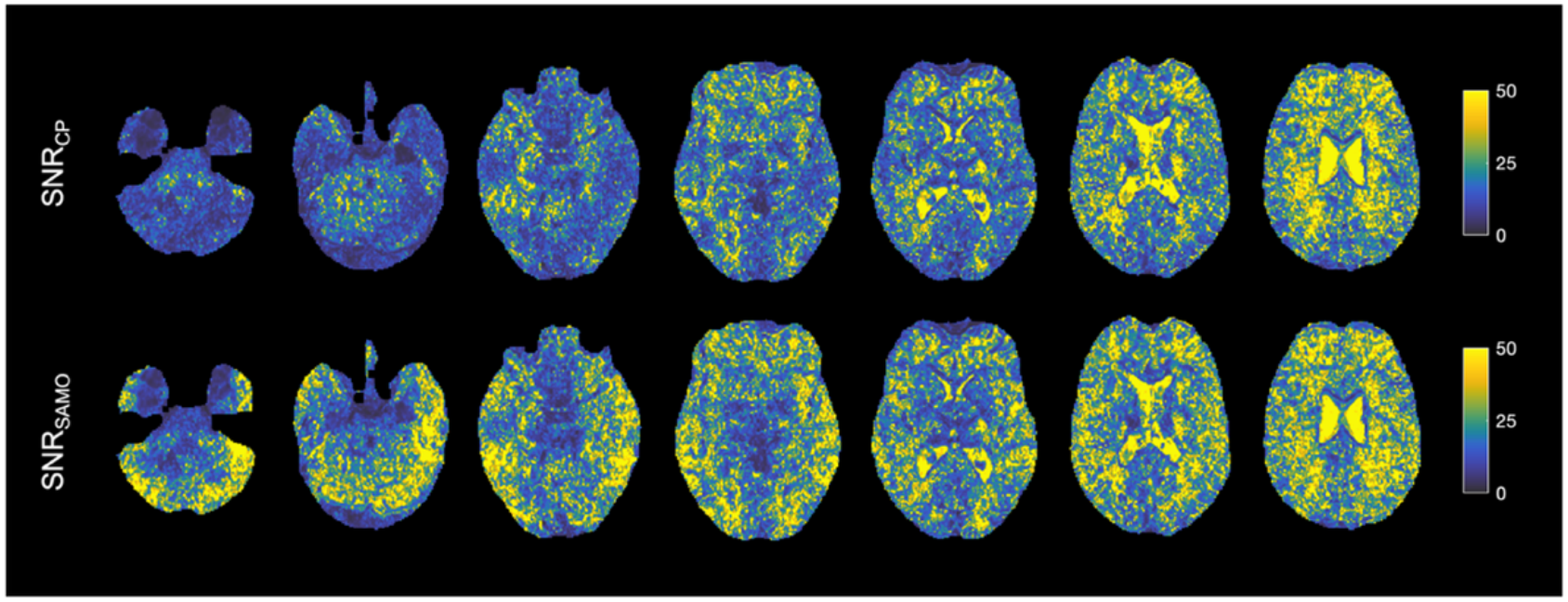
SNR maps calculated from *b* = 0 images for CP mode (top row) and after SAMO correction (bottom row). The SNR map for EP mode is not shown, as CP mode represents the conventional transmit mode and was therefore used as the reference for comparison.

Fig. 4 shows the diffusion-weighted images averaged across directions at three *b*-values (*b* = 1000/2000/3000 s/mm^2^) for CP mode and SAMO-corrected data from a single subject. The images shown were preprocessed and brain extracted. In CP mode, severe signal dropouts were observed in regions affected by 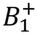 inhomogeneity, which resulted in a marked loss of anatomical details within the temporal lobes and cerebellum. These signal losses became more pronounced at higher *b*-values, leading to further degradation of image quality. In comparison, the SAMO-corrected images demonstrated effective recovery of signal intensities within the inferior regions of the brain. The tissue contrast was well maintained throughout the temporal lobes and cerebellum. Signal and contrast uniformity was substantially improved across all *b*-values.

**Fig. 4.**
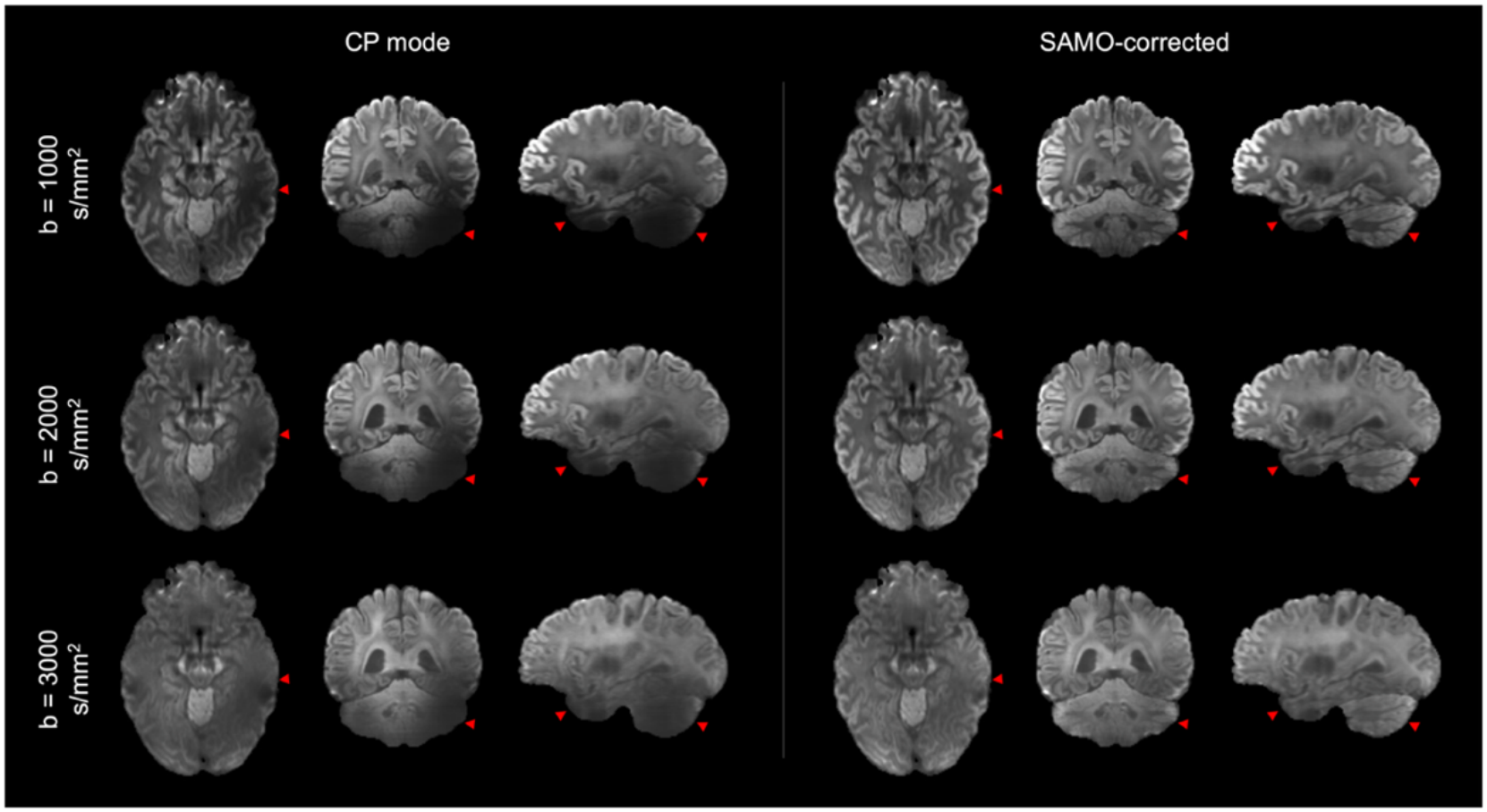
Diffusion-weighted images averaged across directions at *b* = 1000 (top row), 2000 (middle row), and 3000 s/mm^2^ (bottom row) for CP mode and SAMO-corrected data from a single subject. The red arrowheads highlight regions that show significantly improved signal intensity and tissue contrast in the SAMO-corrected images compared to CP mode.

### 3.2 Diffusion tensor fitting performance

Examples of the MD and colour-coded FA maps derived from the diffusion-weighted images are shown in Fig. 5. The implementation of the SAMO method yielded improved tensor fitting performance for both metrics. Specifically, the colour-coded FA map from the SAMO-corrected data showed substantially reduced noise levels in the temporal lobes and cerebellum compared to CP mode. This allowed much clearer delineation and visualisation of principal fibre orientations in regions strongly affected by 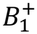 inhomogeneity.

**Fig. 5.**
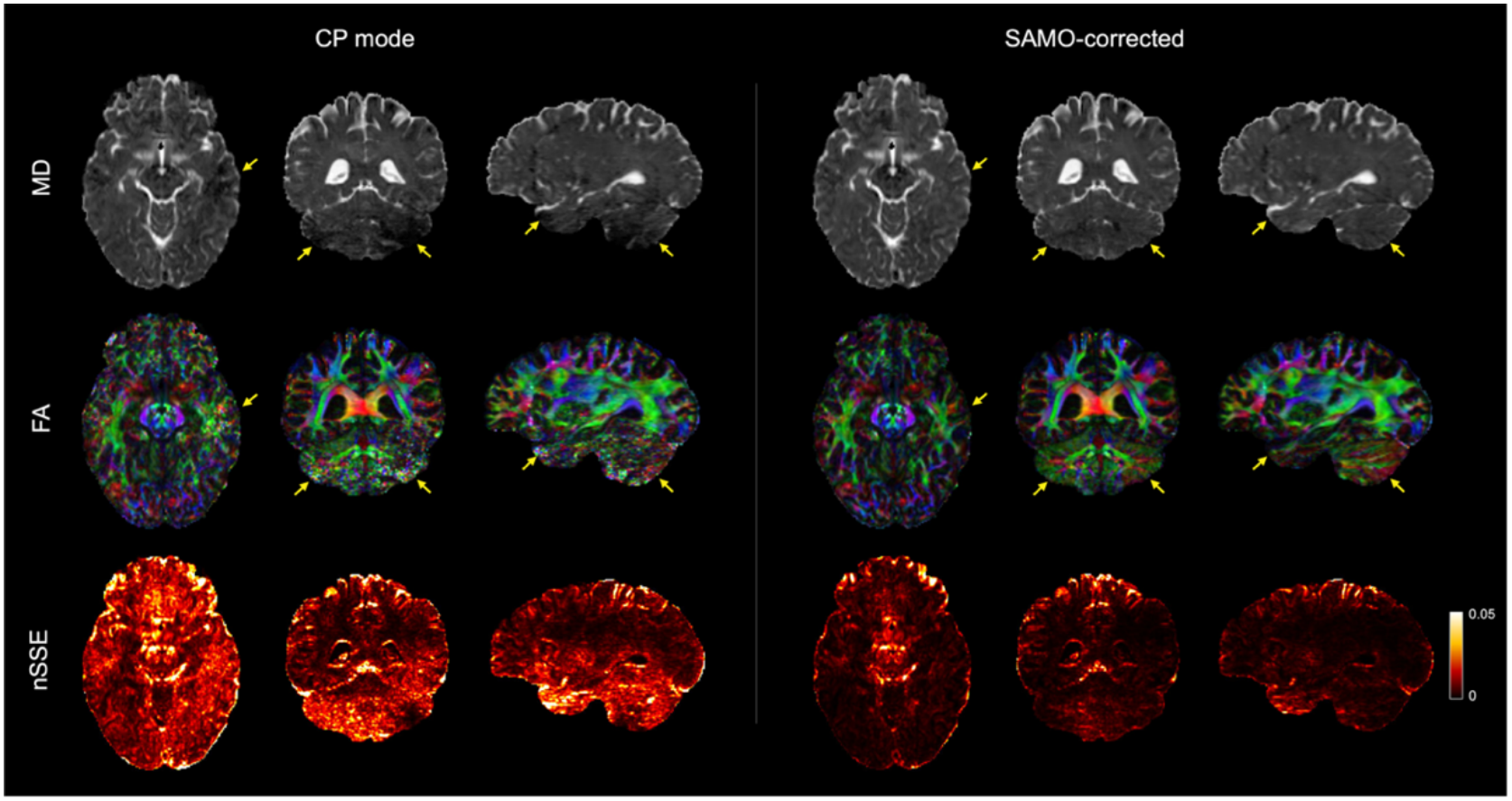
Comparison of diffusion tensor fitting performance between CP mode and SAMO-corrected data. Shown are MD (top row), colour-coded FA (medium row), and corresponding nSSE (bottom row) maps from a single subject. Colours in the FA maps represent principal fibre orientations (red: left-right; green: anterior-posterior; blue: superior-inferior). The yellow arrows highlight areas where there is a major improvement in the SAMO-corrected data compared to CP mode.

When comparing the tensor fitting errors between the CP mode and SAMO-corrected data (Fig. 5), lower nSSE was observed throughout the brain after SAMO correction, especially within the cerebellum and temporal lobes. Subsequent regional analysis (Fig. 6) showed consistently reduced nSSE in the SAMO-corrected data compared to CP mode for all brain ROIs (*p* < 0.01, Bonferroni corrected). The tensor fitting errors decreased by up to 61.4% in the cerebellum and by 48.6% when averaged across the whole brain.

**Fig. 6.**
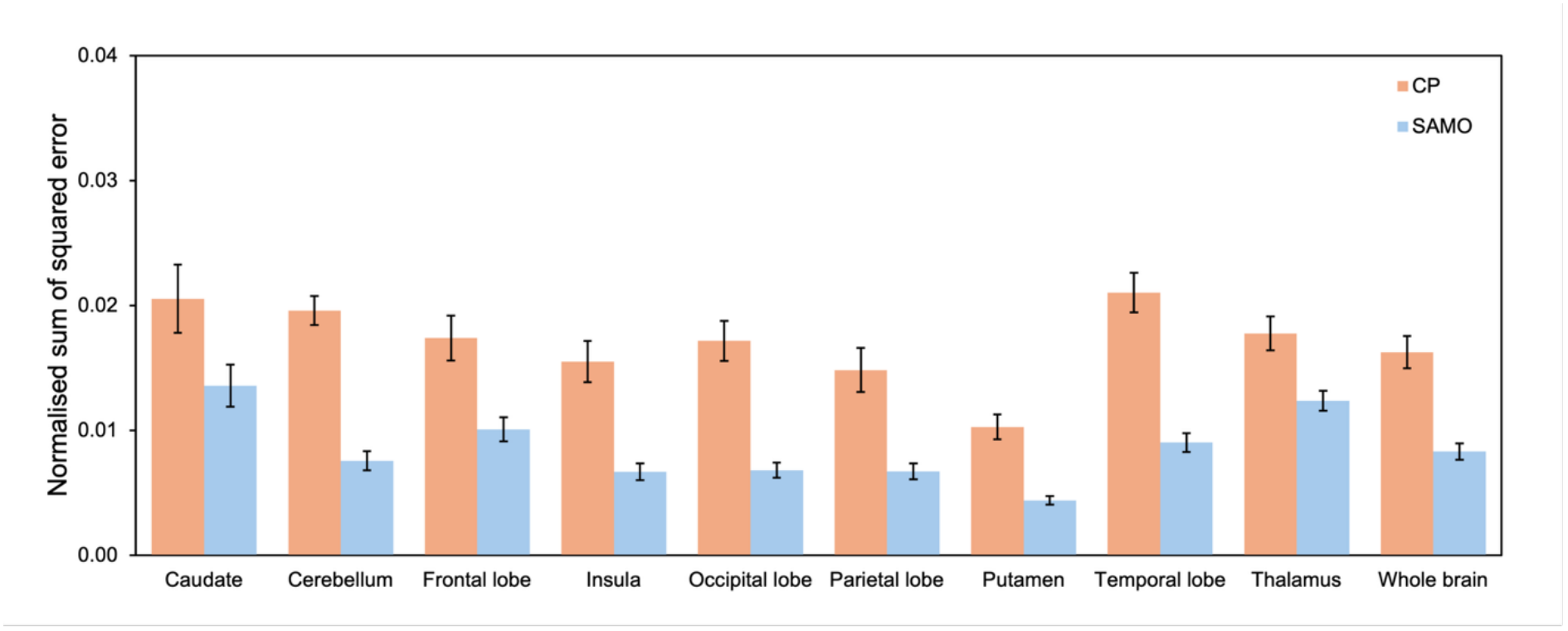
Mean nSSE values from diffusion tensor fitting for nine anatomical regions across 11 subjects. Error bars represent the standard error of the mean. Significant differences between CP mode and SAMO-corrected data were observed in all regions (*p* < 0.01, Bonferroni corrected).

### 3.3 Whole brain tractography results

The group average response functions estimated from the CP mode and SAMO-corrected data were comparable for all three tissue types (see Supplementary Material). Fig. 7 compares the FOD images reconstructed from individual subjects using MSMT-CSD. In CP mode, the FODs produced were particularly noisy and underestimated in the temporal and cerebellar regions. A large number of spurious FOD lobes were produced at the boundaries between white matter and grey matter, as highlighted by the yellow squares. In contrast, the SAMO-corrected data enabled much improved FOD reconstruction in the lower peripheral regions of the brain. FODs showed higher amplitude and substantially fewer spurious lobes, allowing clearer delineation of white matter boundaries and more accurate representation of the underlying fibre populations.

**Fig. 7.**
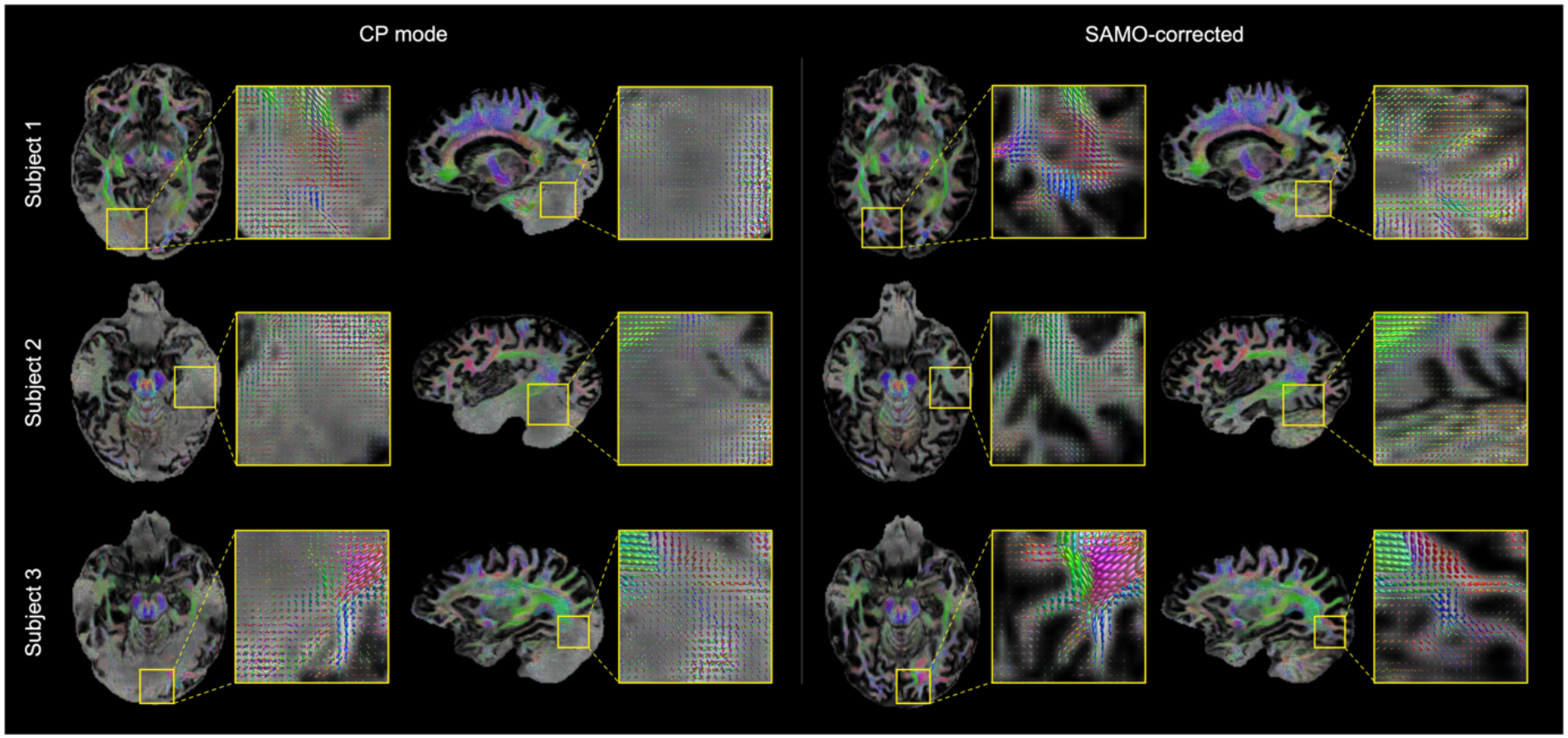
Examples of reconstructed FOD images from CP mode and SAMO-corrected data for three subjects.

Consistent with the qualitative observations, FODs reconstructed from the SAMO-corrected data showed significantly reduced nSSE (*p* < 0.01, Bonferroni corrected) for all brain ROIs when compared to CP mode (Fig. 8). The nSSE averaged across the whole brain decreased by 47.8%, with the reductions most pronounced in the cerebellum (74.3%), followed by the temporal lobes (56%) and the occipital lobes (55.7%).

**Fig. 8.**
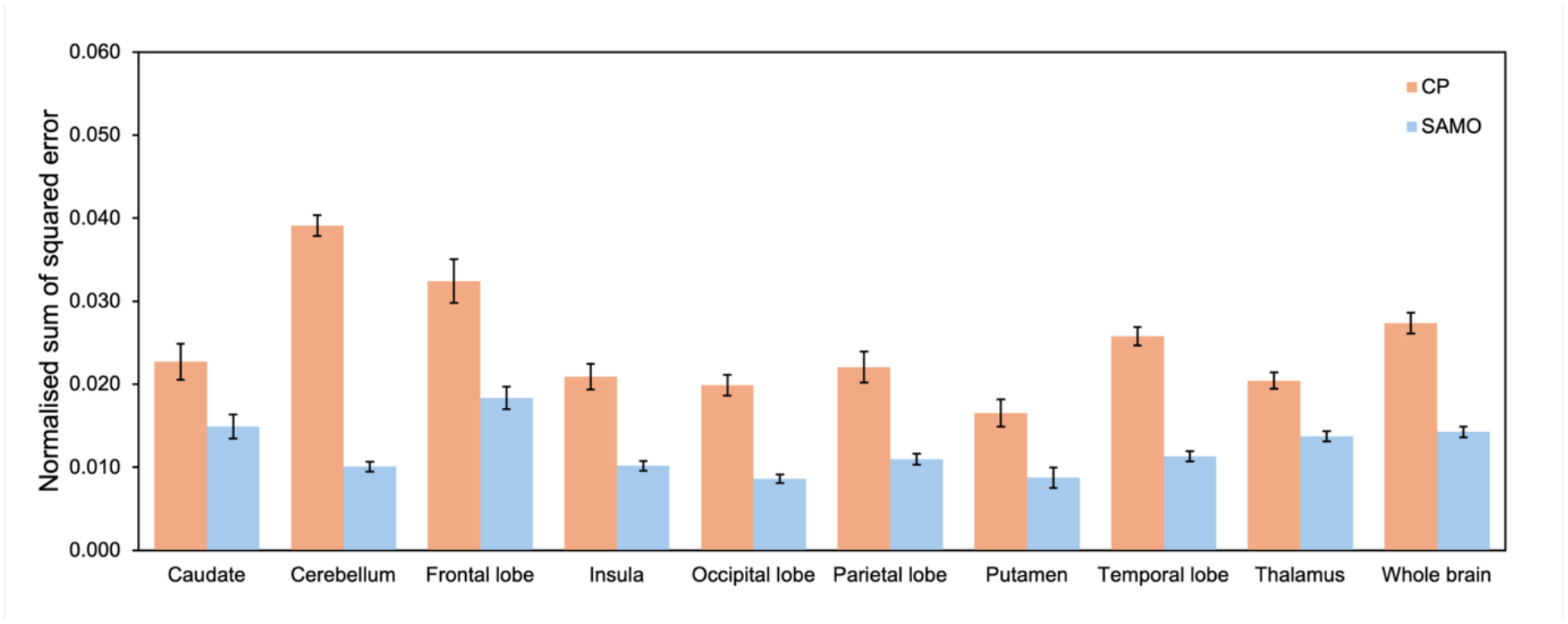
Mean nSSE values from FOD reconstruction for nine anatomical regions across 11 subjects. Error bars represent the standard error of the mean. Significant differences between CP mode and SAMO-corrected data were observed in all regions (*p* < 0.01, Bonferroni corrected).

In addition, the SAMO-corrected data led to improved whole brain tractography compared to CP mode (Fig. 9). The whole brain tractogram generated based on the population FOD template of CP mode contained a large number of false streamlines in the temporal lobes, cerebellum, and inferior parts of the occipital lobes. In these regions, streamlines extended throughout the brain mask without accurately representing the true fibre pathways. On the other hand, the tractogram generated from the SAMO-corrected FOD template showed a significantly reduced number of spurious streamlines and much cleaner fibre trajectories. The reconstruction of fibre pathways within the cerebellum was markedly improved, enabling better visualisation of the underlying cerebellar tracts.

**Fig. 9.**
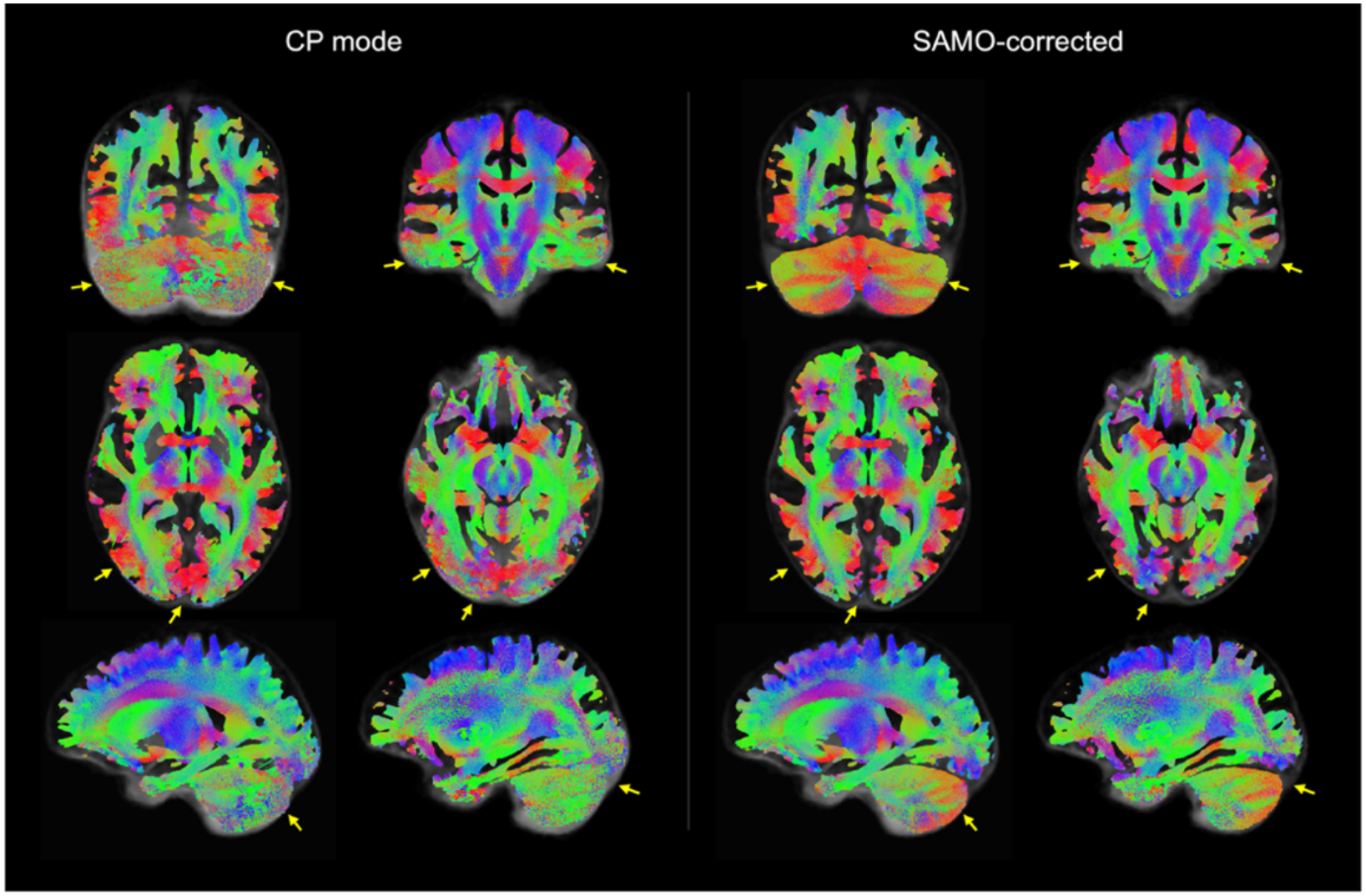
Whole brain tractograms generated using study-specific population FOD templates from CP mode and SAMO-corrected data. The yellow arrows indicate regions where the SAMO-corrected data show a major improvement in fibre tracking and reconstruction.

## 4. Discussion

In this study, we have demonstrated the feasibility and effectiveness of our proposed SAMO method for acquiring high spatial and high angular resolution diffusion MRI data at 7T without the typical 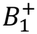 signal dropout. The primary advantage of SAMO is its ease of implementation, which does not require dielectric pads, 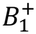 mapping, or dedicated RF pulse designs. By optimally combining the two datasets acquired in CP and EP modes, SAMO enabled effective recovery of signal intensities in the lower brain regions, particularly within the cerebellum and temporal lobes. This led to improved SNR and contrast uniformity across the whole brain, consequently yielding improved estimation of diffusion tensor metrics. The SNR gain from the SAMO-corrected data further translated into improved FOD reconstruction, allowing more clearly defined white matter pathways to be generated in the whole brain tractogram.

The SAMO method combines two sets of diffusion MRI data that have complementary 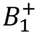 profiles, rather than achieving a uniformly distributed 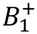 field. As described in the methodology (Section 2.2), signal intensities from the two modes were combined using a weighted sum approach, with greater weights assigned to voxels exhibiting higher SNR in the *b* = 0 images. While two repetitions of CP mode would theoretically increase the SNR by a factor of 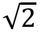, it can be seen in Fig. 3 that the SNR improvements in the temporal and cerebellar regions are far in excess of this. This indicates that the benefit of SAMO could extend beyond the general SNR gain from averaging across repeated scans.

Compared with some of the existing strategies to mitigate 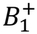 inhomogeneity in diffusion MRI at 7T [10, 11, 16], SAMO offers a practically useful alternative. Dielectric padding represents a comparably simple solution to mitigate signal loss; however, its performance is highly dependent on pad geometry and positioning, and may therefore vary between individual subjects. Moreover, previous studies have reported that the use of dielectric pads may be insufficient to compensate for signal loss in the temporal poles [10, 16]. Our results showed that SAMO was able to recover signal intensities within these regions, as indicated by the red arrow in the sagittal slices of Fig. 4. Although the SNR in the temporal poles from the SAMO-corrected data was still lower compared to other inferior regions of the brain (Fig. 3), this was limited by the SNR achieved with EP mode. While we applied CP and EP modes in this study, future variations on the combination of different phase modes could be explored.

Given that SAMO improves signal uniformity through dataset combination, the degree of 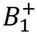 homogeneity achieved may not fully match that of techniques based on direct spatial RF control, such as pTx. We did not directly compare our results with pTx in this work; this will be explored in future studies. However, pTx often requires separate calibration scans and individualised pulse calculations, leading to extended scan times and increased workflow complexity. Universal pTx pulses that eliminate the need for subject-specific calibration scans have been reported in the literature [38], although this also comes at the expense of an increase in SAR. These factors may reduce the practicability of pTx for broader diffusion MRI applications. On the other hand, our proposed SAMO method provides a more straightforward solution and has minimal impact on SAR. On the current vendor we used, the CP and EP modes are default settings that can be chosen with one click. On systems from other vendors, the EP mode may need to be manually configured by uniformly distributing the RF power across all channels, for example, by setting a 90° phase increment rather than a 45° for an 8-channel transmit coil. The ease of implementation of SAMO makes it suitable for clinical or research settings where acquisition simplicity is paramount. There are likely many 7T MRI protocols making use of ultra-high field, for which a diffusion acquisition would be a benefit. Our method could potentially facilitate the integration of diffusion MRI into these ultra-high field studies.

In addition, the SAMO approach may also be applicable to MRI systems operating at field strengths beyond 7T, where increasing 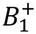 inhomogeneity is expected to further compromise diffusion image quality.

The diffusion analysis results show that the implementation of SAMO could further benefit 7T diffusion MRI studies by providing improved characterisation of whole-brain white matter microstructure. We observed statistically significant reductions in nSSE for both the tensor fitting and FOD estimation, suggesting that SAMO could enhance the robustness of advanced diffusion modelling and improve downstream analysis. While the most prominent improvements in tensor fitting and FOD reconstruction were observed in the temporal lobes and cerebellar regions, Fig. 6 and Fig. 8 demonstrate that SAMO also improved diffusion modelling quality across many other anatomical regions. This could be particularly useful for diffusion MRI studies seeking to leverage the higher spatial resolution of 7T for detecting white matter changes throughout the brain.

One major limitation of SAMO is the doubled scan time due to the need to acquire two sets of diffusion MRI data. A longer acquisition time can increase subject discomfort and the likelihood of motion-related artefacts. Depending on the specific research objectives, a reduced number of gradient directions and *b*-values may be sufficient for certain studies, thereby allowing a shorter scan time. The use of advanced simultaneous multi-slice (SMS) imaging techniques with multi-band excitation can also lead to a substantial reduction in the total acquisition time [39, 40]. In our study, a multi-band factor of 2 was used to accelerate the acquisition. Furthermore, deep learning-based approaches have provided possibilities to reduce the angular sampling requirement for diffusion MRI while maintaining the quality and accuracy of tensor estimation and FOD reconstruction [41, 42]. Of note, we did not specifically control for potential T_1_-weighting differences when combining CP and EP modes. Given that a prolonged TR (i.e., 7000 ms) was used, which was more than five times the T_1_ values for white matter at 7T [43], the influence of T_1_-related effects on the resulting signal was expected to be minimal. As such, in cases where a shorter TR is used to reduce the total scan time, residual T_1_-weighting effects should be considered, as they may introduce bias to the quantification of diffusion metrics. Besides, another limitation in the implementation of SAMO is the need for a multi-channel transmit coil, which enables the generation of different phase modes.

## 5. Conclusion

This study presents the results of SAMO for recovering signal loss due to 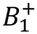 inhomogeneity in whole-brain diffusion MRI at 7T. By acquiring and subsequently combining CP and EP modes that have complementary 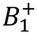 homogeneity profiles, the SAMO method leads to increased SNR and contrast uniformity throughout the brain, particularly within the cerebellar and temporal regions. This in turn improved the quality of downstream diffusion tensor modelling and FOD reconstruction, as well as whole brain tractography. As an alternative to existing 7T diffusion MRI acquisition protocols, SAMO can be implemented on 7T MRI systems without requiring dielectric pads or dedicated RF pulse designs.

## Acknowledgements

The authors acknowledge the facilities and technical and scientific assistance of the Australian National Imaging Facility, a National Collaborative Research Infrastructure Strategy (NCRIS) capability, at the Melbourne Brain Centre Imaging Unit (MBCIU), The University of Melbourne. The authors would also like to thank Braden Thai for assisting with data collection, and Tudor Sava for helping with data retrieval and access. RM is the recipient of an Australian Research Council Discovery Early Career Researcher Award (project number: DE240101035) and University of Melbourne Establishment Grant. YC is supported by the Commonwealth through an Australian Government Research Training Program Scholarship [DOI: https://doi.org/10.82133/C42F-K220] and the Rowden White Scholarship from The University of Melbourne.

## References

1. Le Bihan D. Looking into the functional architecture of the brain with diffusion MRI. Nature reviews neuroscience. 2003;4(6):469–80. 10.1038/nrn1119

2. Alexander DC, Dyrby TB, Nilsson M, Zhang H. Imaging brain microstructure with diffusion MRI: practicality and applications. NMR in Biomedicine. 2019;32(4):e3841. 10.1002/nbm.3841

3. Gallichan D. Diffusion MRI of the human brain at ultra-high field (UHF): A review. Neuroimage. 2018;168:172–80. 10.1016/j.neuroimage.2017.04.037

4. Van de Moortele PF, Akgun C, Adriany G, Moeller S, Ritter J, Collins CM, et al. B1 destructive interferences and spatial phase patterns at 7 T with a head transceiver array coil. Magnetic resonance in medicine. 2005;54(6):1503–18. 10.1002/mrm.20708

5. Vaughan JT, Garwood M, Collins C, Liu W, DelaBarre L, Adriany G, et al. 7T vs. 4T: RF power, homogeneity, and signal-to-noise comparison in head images. Magnetic Resonance in Medicine: An Official Journal of the International Society for Magnetic Resonance in Medicine. 2001;46(1):24–30. 10.1002/mrm.1156

6. Uğurbil K. Imaging at ultrahigh magnetic fields: History, challenges, and solutions. Neuroimage. 2018;168:7–32. 10.1016/j.neuroimage.2017.07.007

7. Wu W, Poser BA, Douaud G, Frost R, In M-H, Speck O, et al. High-resolution diffusion MRI at 7T using a three-dimensional multi-slab acquisition. NeuroImage. 2016;143:1–14. 10.1016/j.neuroimage.2016.08.054

8. Haines K, Smith N, Webb A. New high dielectric constant materials for tailoring the B1+ distribution at high magnetic fields. Journal of magnetic resonance. 2010;203(2):323–7. 10.1016/j.jmr.2010.01.003

9. Yang QX, Mao W, Wang J, Smith MB, Lei H, Zhang X, et al. Manipulation of image intensity distribution at 7.0 T: passive RF shimming and focusing with dielectric materials. Journal of Magnetic Resonance Imaging: An Official Journal of the International Society for Magnetic Resonance in Medicine. 2006;24(1):197–202. 10.1002/jmri.20603

10. Vu AT, Auerbach E, Lenglet C, Moeller S, Sotiropoulos SN, Jbabdi S, et al. High resolution whole brain diffusion imaging at 7 T for the Human Connectome Project. Neuroimage. 2015;122:318–31. 10.1016/j.neuroimage.2015.08.004

11. Balchandani P, Qiu D. Semi-adiabatic Shinnar–Le Roux pulses and their application to diffusion tensor imaging of humans at 7T. Magnetic resonance imaging. 2014;32(7):804–12. 10.1016/j.mri.2014.04.003

12. Dyvorne H, O’Halloran R, Balchandani P. Ultrahigh field single-refocused diffusion weighted imaging using a matched-phase adiabatic spin echo (MASE). Magnetic resonance in medicine. 2016;75(5):1949–57. 10.1002/mrm.25790

13. Abbasi-Rad S, Cloos MA, Jin J, O’Brien K, Barth M. B 1+ inhomogeneity mitigation for diffusion weighted MRI at 7T using TR-FOCI pulses. Magnetic Resonance in Medicine. 2024;91(6):2508–18. 10.1002/mrm.30024

14. Katscher U, Börnert P, Leussler C, Van Den Brink JS. Transmit sense. Magnetic Resonance in Medicine: An Official Journal of the International Society for Magnetic Resonance in Medicine. 2003;49(1):144–50. 10.1002/mrm.10353

15. Zhu Y. Parallel excitation with an array of transmit coils. Magnetic Resonance in Medicine: An Official Journal of the International Society for Magnetic Resonance in Medicine. 2004;51(4):775–84. 10.1002/mrm.20011

16. Wu X, Auerbach EJ, Vu AT, Moeller S, Lenglet C, Schmitter S, et al. High-resolution whole-brain diffusion MRI at 7T using radiofrequency parallel transmission. Magnetic resonance in medicine. 2018;80(5):1857–70. 10.1002/mrm.27189

17. Zhang M, Ding B, Dragonu I, Liebig P, Rodgers CT. Dynamic parallel transmit diffusion MRI at 7T. Magnetic Resonance Imaging. 2024;111:35–46. 10.1016/j.mri.2024.03.037

18. Moffat BA, Williams RA, Glarin RA, Thai B, Ponsford J, Rowe CC. Serial Acquisition of radiofrequency pulse MOdes (SAMO) for correction of transmit field inhomogeneities in ultra high field (7T) diffusion MRI. Proceedings of the Annual Meeting of ISMRM & ISMRT; 2023; Toronto, Canada.

19. Orzada S, Maderwald S, Poser BA, Bitz AK, Quick HH, Ladd ME. RF excitation using time interleaved acquisition of modes (TIAMO) to address B1 inhomogeneity in high-field MRI. Magnetic Resonance in Medicine. 2010;64(2):327–33. 10.1002/mrm.22527

20. Moeller S, Yacoub E, Olman CA, Auerbach E, Strupp J, Harel N, et al. Multiband multislice GE-EPI at 7 tesla, with 16-fold acceleration using partial parallel imaging with application to high spatial and temporal whole-brain fMRI. Magnetic resonance in medicine. 2010;63(5):1144–53. 10.1002/mrm.22361

21. Cordero-Grande L, Christiaens D, Hutter J, Price AN, Hajnal JV. Complex diffusion-weighted image estimation via matrix recovery under general noise models. Neuroimage. 2019;200:391–404. 10.1016/j.neuroimage.2019.06.039

22. Tournier J-D, Smith R, Raffelt D, Tabbara R, Dhollander T, Pietsch M, et al. MRtrix3: A fast, flexible and open software framework for medical image processing and visualisation. Neuroimage. 2019;202:116137. 10.1016/j.neuroimage.2019.116137

23. Avants BB, Tustison N, Song G. Advanced normalization tools (ANTS). Insight j. 2009;2(365):1–35. 10.54294/uvnhin

24. Jenkinson M, Beckmann CF, Behrens TE, Woolrich MW, Smith SM. Fsl. Neuroimage. 2012;62(2):782–90. 10.1016/j.neuroimage.2011.09.015

25. Fischl B. FreeSurfer. Neuroimage. 2012;62(2):774–81. 10.1016/j.neuroimage.2012.01.021

26. Kellner E, Dhital B, Kiselev VG, Reisert M. Gibbs-ringing artifact removal based on local subvoxel-shifts. Magnetic resonance in medicine. 2016;76(5):1574–81. 10.1002/mrm.26054

27. Andersson JL, Skare S, Ashburner J. How to correct susceptibility distortions in spin-echo echo-planar images: application to diffusion tensor imaging. Neuroimage. 2003;20(2):870–88. 10.1016/S1053-8119(03)00336-7

28. Andersson JL, Graham MS, Zsoldos E, Sotiropoulos SN. Incorporating outlier detection and replacement into a non-parametric framework for movement and distortion correction of diffusion MR images. Neuroimage. 2016;141:556–72. 10.1016/j.neuroimage.2016.06.058

29. Andersson JL, Sotiropoulos SN. An integrated approach to correction for off-resonance effects and subject movement in diffusion MR imaging. Neuroimage. 2016;125:1063–78. 10.1016/j.neuroimage.2015.10.019

30. Hoopes A, Mora JS, Dalca AV, Fischl B, Hoffmann M. SynthStrip: skull-stripping for any brain image. NeuroImage. 2022;260:119474. 10.1016/j.neuroimage.2022.119474

31. Basser PJ, Mattiello J, LeBihan D. Estimation of the effective self-diffusion tensor from the NMR spin echo. Journal of Magnetic Resonance, Series B. 1994;103(3):247–54. 10.1006/jmrb.1994.1037

32. Dhollander T, Mito R, Raffelt D, Connelly A. Improved white matter response function estimation for 3-tissue constrained spherical deconvolution. Proc Intl Soc Mag Reson Med; 2019.

33. Jeurissen B, Tournier J-D, Dhollander T, Connelly A, Sijbers J. Multi-tissue constrained spherical deconvolution for improved analysis of multi-shell diffusion MRI data. NeuroImage. 2014;103:411–26. 10.1016/j.neuroimage.2014.07.061

34. Raffelt D, Dhollander T, Tournier JD, Tabbara R, Smith RE, Pierre E, et al. Bias field correction and intensity normalisation for quantitative analysis of apparent fibre density. Proc Intl Soc Mag Reson Med; 2017.

35. Raffelt D, Tournier J-D, Fripp J, Crozier S, Connelly A, Salvado O. Symmetric diffeomorphic registration of fibre orientation distributions. Neuroimage. 2011;56(3):1171–80. 10.1016/j.neuroimage.2011.02.014

36. Smith RE, Tournier J-D, Calamante F, Connelly A. SIFT: Spherical-deconvolution informed filtering of tractograms. Neuroimage. 2013;67:298–312. 10.1016/j.neuroimage.2012.11.049

37. Avants BB, Epstein CL, Grossman M, Gee JC. Symmetric diffeomorphic image registration with cross-correlation: evaluating automated labeling of elderly and neurodegenerative brain. Medical image analysis. 2008;12(1):26–41. 10.1016/j.media.2007.06.004

38. Laufenberg M, Löwen D, Ferreira M, Boulant N, Faber J, Stöcker T. Whole-Brain Diffusion MRI at 7T With Universal Multiband GRAPE pTx Pulses. Magnetic Resonance in Medicine. 2026. 10.1002/mrm.70588

39. Barth M, Breuer F, Koopmans PJ, Norris DG, Poser BA. Simultaneous multislice (SMS) imaging techniques. Magnetic resonance in medicine. 2016;75(1):63–81. 10.1002/mrm.25897

40. Feinberg DA, Moeller S, Smith SM, Auerbach E, Ramanna S, Glasser MF, et al. Multiplexed echo planar imaging for sub-second whole brain FMRI and fast diffusion imaging. PloS one. 2010;5(12):e15710. 10.1371/journal.pone.0015710

41. Tian Q, Bilgic B, Fan Q, Liao C, Ngamsombat C, Hu Y, et al. DeepDTI: High-fidelity sixdirection diffusion tensor imaging using deep learning. NeuroImage. 2020;219:117017. 10.1016/j.neuroimage.2020.117017

42. Bartlett JJ, Davey CE, Johnston LA, Duan J. Recovering high-quality fiber orientation distributions from a reduced number of diffusion-weighted images using a model-driven deep learning architecture. Magnetic Resonance in Medicine. 2024;92(5):2193–206. 10.1002/mrm.30187

43. Wright P, Mougin O, Totman J, Peters A, Brookes M, Coxon R, et al. Water proton T 1 measurements in brain tissue at 7, 3, and 1.5 T using IR-EPI, IR-TSE, and MPRAGE: results and optimization. Magnetic Resonance Materials in Physics, Biology and Medicine. 2008;21(1):121. 10.1007/s10334-008-0104-8

