## Supplementary Material for "Serial Acquisition of radiofrequency pulse MOdes (SAMO) to mitigate *B*+1 inhomogeneity in diffusion MRI at 7T"

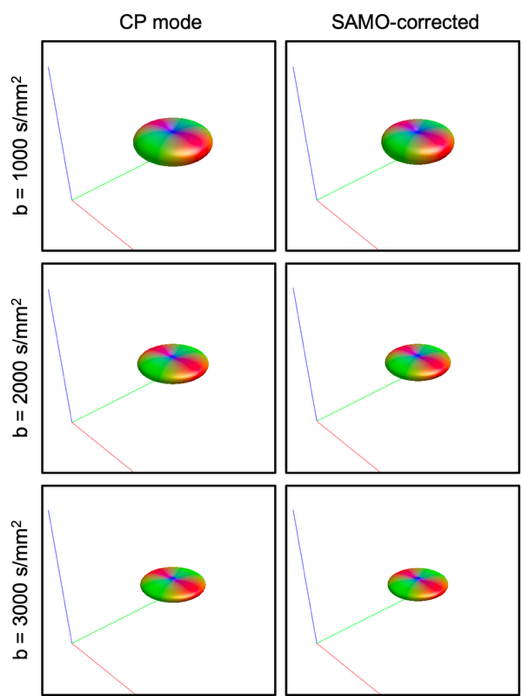

**Fig. S1.** Visualisations of the group average white matter response functions estimated from the CP mode and SAMO-corrected data across three *b*-values.

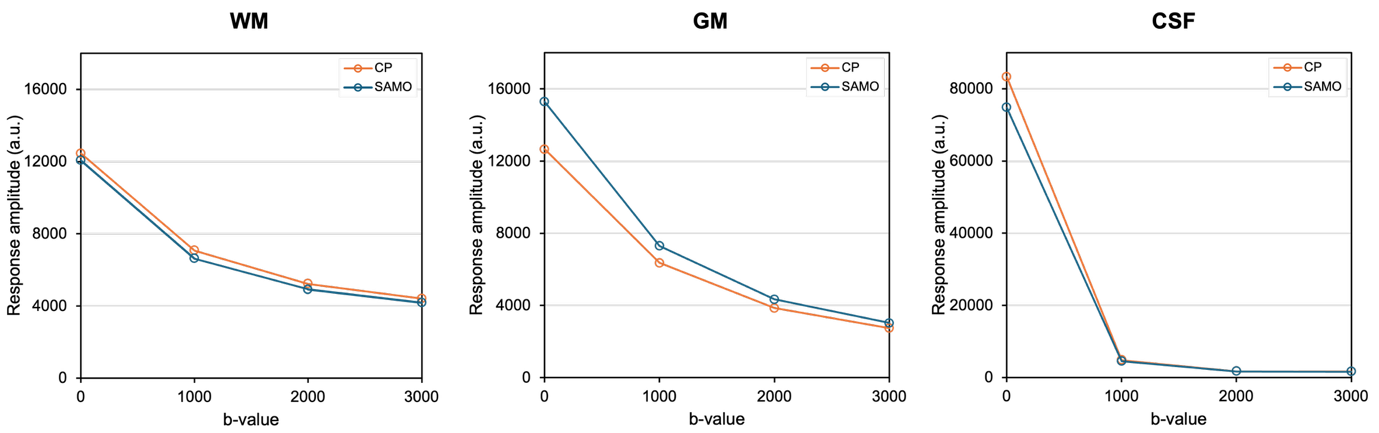

**Fig. S2.** Comparison of response function amplitudes estimated from the CP mode and SAMO-corrected data for white matter (WM), grey matter (GM), and cerebrospinal fluid (CSF). For each tissue type, the response function amplitude is plotted against *b*-value (1000, 2000, and 3000 s/mm^2^).
